# The Protection of Gα_z_-null Non-obese Diabetic Female Mice From Type 1 Diabetes is not β-cell Autonomous

**DOI:** 10.64898/2026.12.16.774551

**Authors:** Amanda E. Allender, Rachel J. Fenske, Darby C. Peter, Haley N. Wienkes, Liam D. Hurley, Madelaine R. Sweeney, Krish Ghelani, Satbyol Kang, Anupama Singh, Karla Esbona, Michelle E. Kimple

## Abstract

Type 1 diabetes is an autoimmune disease characterized by immune-mediated destruction of insulin-producing β-cells, ultimately leading to decreased functional β-cell mass and dysregulated glycemic control. Previously, we showed full-body deletion of the alpha subunit of the G_z_ protein, Gα_z_, protects female non-obese diabetic (NOD) mice from developing type 1 diabetes-like hyperglycemia. Full-body Gα_z_ knockout (KO) NOD females exhibited reduced islet immune cell infiltration and β-cell apoptosis, and increased insulin-positive β-cell area and β-cell proliferation compared to wild-type (WT) controls. Because Gα_z_ protein is thought to have limited tissue distribution, we hypothesized the protection of Gα_z_ KO females from diabetes development is β-cell autonomous. In this study, we generated a β-cell specific knockout of Gα_z_ (Gα_z_ βKO) in the NOD background and performed full-body metabolic and islet phenotyping from 4 to 35 weeks of age. Contrary to expectations, there was no significant difference in disease-free survival between Gα_z_ βKO females as compared to WT Cre-positive (Cre+) controls when the mice were aged to 35 weeks. Histological analyses of pancreas slide sections revealed no differences in islet immune cell infiltration, insulin-positive pancreas area, β-cell apoptosis, β-cell proliferation, or β-cell maturity between groups. Yet, oral glucose tolerance tests performed at two time points revealed Gα_z_ βKO mice have improved glucose tolerance as compared to WT Cre+ controls. In sum, although the improved glucose tolerance of Gα_z_ βKO females does phenocopy that of the full-body KO, we conclude the full protective effects of Gα_z_ loss on female NOD diabetes development are not β-cell autonomous.

## Introduction

Type 1 diabetes (T1D) is an autoimmune disease that is growing in prevalence in youth and adults (1–3). Although T1D is characterized primarily as a loss of β-cell mass as a direct result of immune-mediated β-cell destruction, a growing body of evidence suggests the β-cell is not a passive player in this dysfunctional immune response (4). β-cell factors, both secreted and intra-cellular signaling molecules, are thought to be pathological contributors to disease onset and progression. The interaction of β-cells with other islet cell types and immune cells in their microenvironment can drive or inhibit insulin secretion. β-cells secrete autoantigens, primarily preproinsulin, that are recognized by cytotoxic T lymphocytes (CTL) and trigger targeting of the β-cell for attack (5,6). β-cells are also prone to endoplasmic reticulum (ER) stress due to their high secretory demand, which amplifies the immunogenicity of autoantigen secretion (7). β-cells must make and store high quantities of insulin to dynamically regulate insulin secretion in response to glucose. To maintain high secretory capacity, β-cells must be able to upregulate pathways that promote insulin secretion and resilience to β-cell stress.

Cyclic adenosine monophosphate (cAMP) is a central amplifier of β-cell insulin secretion (8). Cyclic AMP levels are maintained through a balance of cAMP production by adenylyl cyclases (ACs) and cAMP degradation by phosphodiesterases (PDEs) (9,10). Type 2 diabetes therapeutics that work, in part, by stimulating β-cell cAMP production (i.e., glucagon-like peptide 1 receptor agonists: GLP1-RAs) have been proven clinically effective in improving β-cell function, thereby lowering HbA1c (11,12). With evidence primarily from rodent models for stimulating β-cell proliferation and survival, their usefulness as adjuvant therapies in patients with T1D is currently being investigated (13–16).

We have previously established the alpha subunit of the heterotrimeric G_z_ protein, Gα_z_, as an important negative regulator of β-cell cAMP production and downstream function, proliferation, and survival (17–21). Mice globally lacking Gα_z_ have enhanced glucose clearance and are protected from developing hyperglycemia and glucose intolerance in a number of mouse models of diabetes, including the non-obese diabetic (NOD) model of spontaneous T1D (17–20). When co-administered a sub-therapeutic dose of the GLP1-RA, exendin-4, full-body Gα_z_ knockout mice (FΒKO) in the C57BL/6N background are protected from developing hyperglycemia after multiple low dose streptozotocin (MLD-STZ) induction of T1D (17). In both the NOD and MLD-STZ models, global loss of Gα_z_ is associated with improved β-cell function, reduced β-cell apoptosis, and increased β-cell replication (17,18). As Gα_z_ βKO mice in the C57BL/6J background are similarly protected from MLD-STZ as the FΒKO (17,18), the T1D protection phenotype appears best explained by a β-cell-centric model.

To determine if β-cell Gα_z_ is the driver of T1D-like pathophysiology in the NOD background, we back-crossed the Gα_z_ βKO mutation into the NOD background for 10 generations, confirming preservation of NOD loci. We characterized disease progression and penetrance in NOD females using overt disease penetrance, glucose tolerance tests, and histological approaches to characterize islet insulitis and β-cell proliferation, apoptosis, maturity, and area.

## Results

### β-cell Gα_z_ loss does not protect female NOD mice from hyperglycemia development

To determine if β-cell specific loss of Gα_z_ protects female NOD mice from developing hyperglycemia, WT Cre-positive (Cre+) and Gα_z_ βKO female NOD mice were aged out to 35 weeks, and hyperglycemia development was monitored by weekly random-fed blood glucose measurement. Individual random-fed blood glucose levels are shown in Figure 1A. As is evident by the individual plotted lines of the WT Cre+ and Gα_z_ βKO mice, multiple mice in each genotype developed sustained hyperglycemia. The data is represented as a disease-free survival curve in Figure 1B, with disease defined as a random-fed blood glucose over 250 mg/dl for two consecutive weeks. 13 out of 32 WT Cre+ mice developed disease by 35 weeks (59% survival), and 4 out of 14 Gα_z_ βKO mice developed disease by 35 weeks (71% survival). A log-rank (Mantel-cox) test was performed to compare survival between genotypes, and the difference in survival between WT Cre+ and Gα_z_ βKO female NOD mice was not statistically significant (p=0.4715).

**Figure 1:**
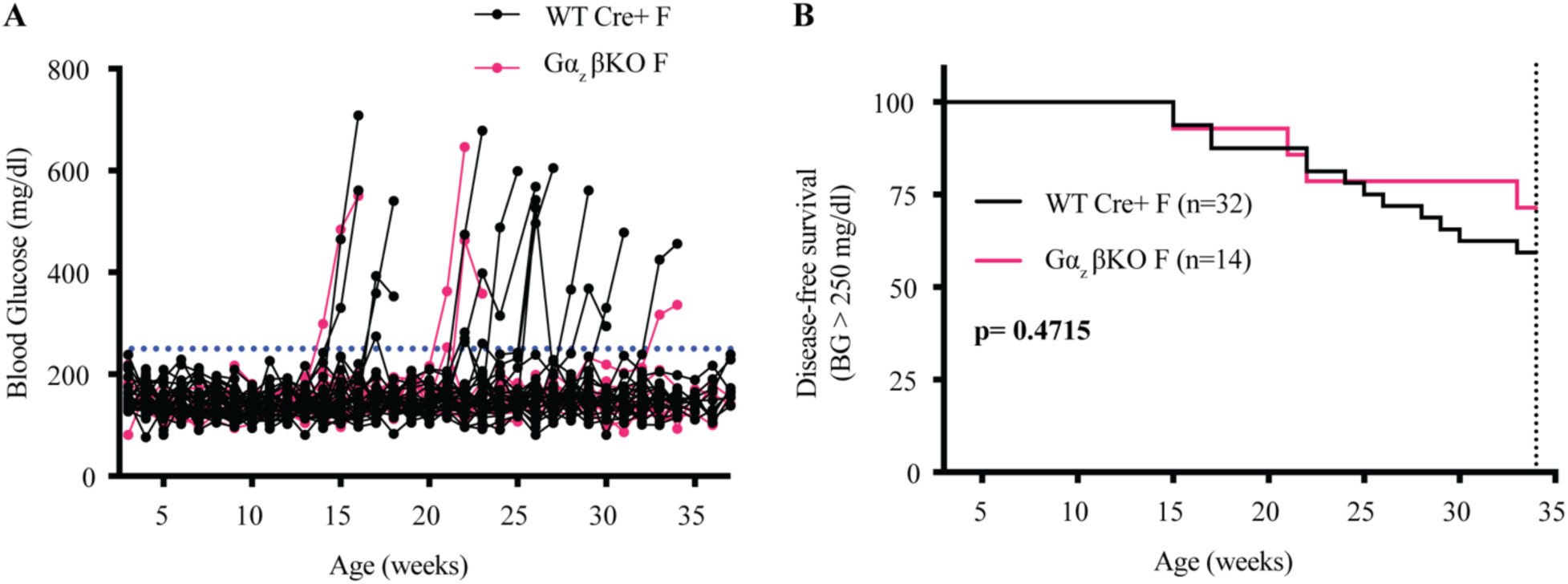
β-cell Gα_z_ loss does not protect female NOD mice from developing hyperglycemia. A: Individual random-fed blood glucose levels of female WT Cre+ and Gα_z_ βKO NOD mice until 35 weeks of age. The dotted line at 250 mg/dl represents hyperglycemia threshold. Each mouse is represented as an individual plotted line. B: Disease-free survival of female WT Cre+ and Gα_z_ βKO NOD mice. Disease is defined as random-fed blood glucose over 250 mg/dL for two consecutive weeks. Survival curves between genotype are compared by log-rank (Mantel-cox) test, and the difference between survival was determined to be not significant (p=0.4715).

### β-cell Gα_z_ loss improves glucose tolerance in 12–13-week-old female NOD mice

To determine if female Gα_z_ βKO NOD mice had improved glucose tolerance, we performed oral glucose tolerance tests (OGTTs) prior to the predicted start of disease development (12-13 weeks-of-age). Mean 4-6 h fasting blood glucose levels were similar between WT Cre+ and Gα_z_ βKO mice, with no significant differences between groups (Figure 2A). Gα_z_ βKO mice have lower blood glucose compared to WT Cre mice at 15 and 30 minutes after glucose challenge (Figure 2B). Area under the curve (AUC) calculation shows that Gα_z_ βKO mice have a significantly lower AUC compared to WT Cre+ mice (Figure 2C).

**Figure 2:**
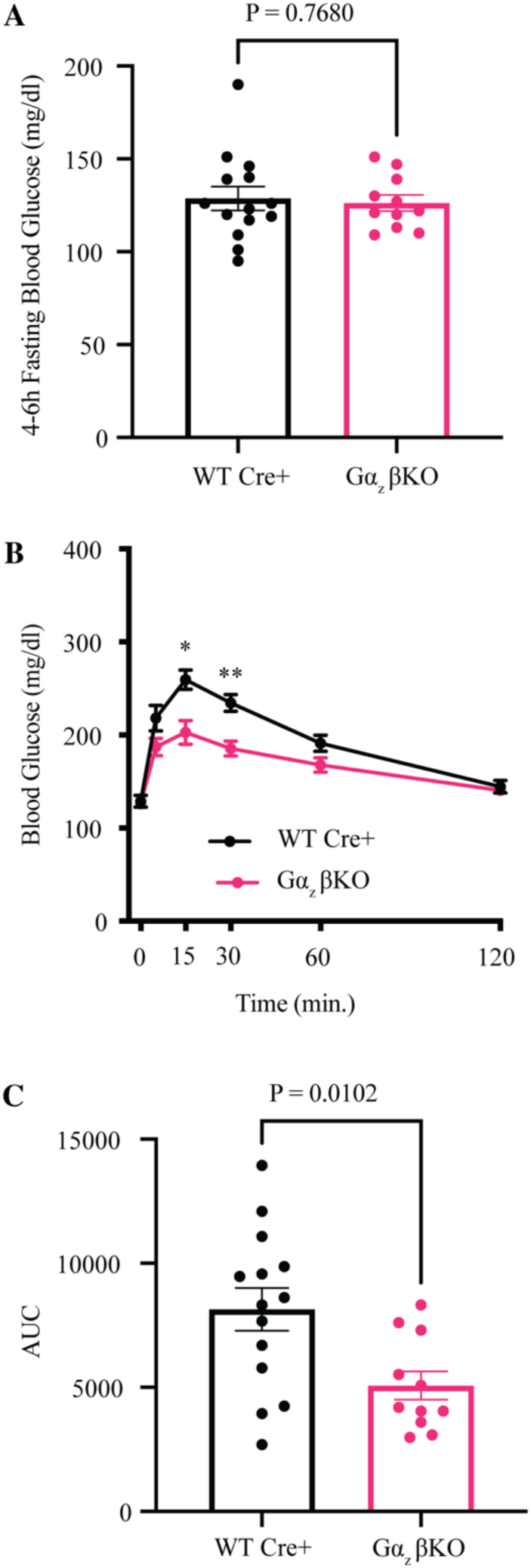
At 12-13 weeks of age, female Gα_z_ βKO Cre NOD mice have improved glucose tolerance. A: Mean fasting blood glucose levels of female WT Cre+ and Gα_z_ βKO Cre NOD mice. Data represented as mean ± SEM. N= 11-14 mice. Mean fasting blood glucose compared by an unpaired t test, two-tailed. B: Oral glucose tolerance test, data compared via 2way ANOVA with Holm-Šídák’s multiple comparisons test. *: p=0.0122. **: p=0.0031. C: Mean area under the curve (AUC) of OGTT. Calculated using total peak area. Data represented as mean ± SEM. N= 11-14 mice. Mean AUC compared by an unpaired t test, two-tailed.

### Improved glucose tolerance of Gα_z_ βKO mice is sustained at 28-29 weeks

To determine the durability of improved glucose tolerance of Gα_z_ βKO mice, OGTTs were repeated at 28–29 weeks-of-age. Like at the earlier timepoint, the mean 4-6 h fasting blood glucoses values were not significantly different between WT Cre+ and Gα_z_ βKO mice (Figure 3A). OGTT data shows that Gα_z_ βKO mice have significantly lower blood glucose compared to WT Cre+ mice at 15 minutes following oral glucose challenge (Figure 3B). The improvement in the OGTT AUC with β-cell Gα_z_ loss is maintained at 28-29 weeks-of-age (Figure 3C).

**Figure 3:**
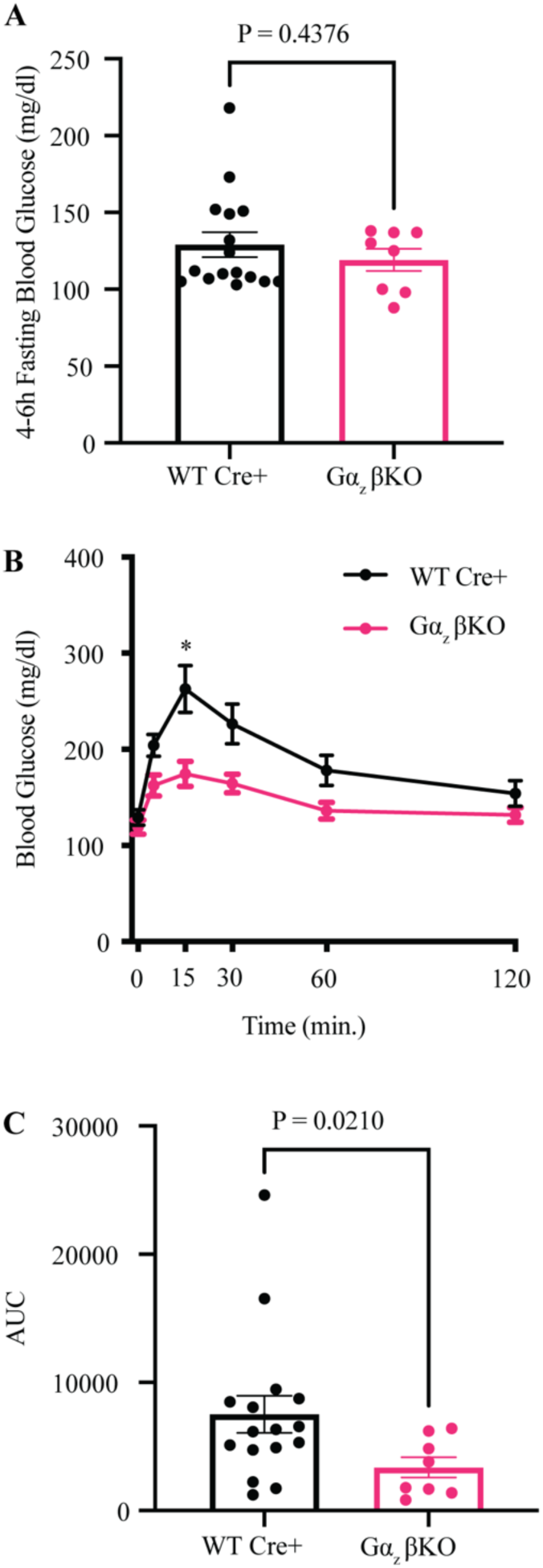
At 28-29 weeks of age, female Gα_z_ βKO NOD mice have improved glucose tolerance. A: Mean fasting blood glucose levels of female WT Cre+ and Gα_z_ βKO NOD mice. Data represented as mean ± SEM. N= 8-16 mice. Mean fasting blood glucose compared by unpaired t test, two-tailed. B: Oral glucose tolerance test, data compared via 2way ANOVA. *: p=0.0282. N= 8-16 mice. C: Mean AUC (via total peak area) of OGTT, data represented as mean ± SEM. N= 8-16 mice. Data compared via unpaired t test with Welch’s correction, two-tailed.

### β-cell Gα_z_ loss does not improve islet insulitis in female NOD mice

Immune-cell infiltration of the islet (i.e., insulitis) is a hallmark of T1D. To determine if Gα_z_ βKO mice had altered insulitis, we collected pancreas sections and quantified islet insulitis on hematoxylin and eosin (H&E)-stained pancreas sections. Islets were scored using a well-accepted scale from 0 (no immune cell infiltration) to 4 (complete immune cell infiltration). Islet insulitis was quantified at 16-19 weeks-of-age. Mean insulitis scores show that there is no significant difference in insulitis between WT Cre+ and Gα_z_ βKO NOD mice (Figures 4A). The score distribution of islets between genotypes is also shown (Figures 4B). Representative images (Figure 4E) show immune-cell infiltration of the islet in both WT Cre+ and Gα_z_ βKO female NOD mice.

**Figure 4:**
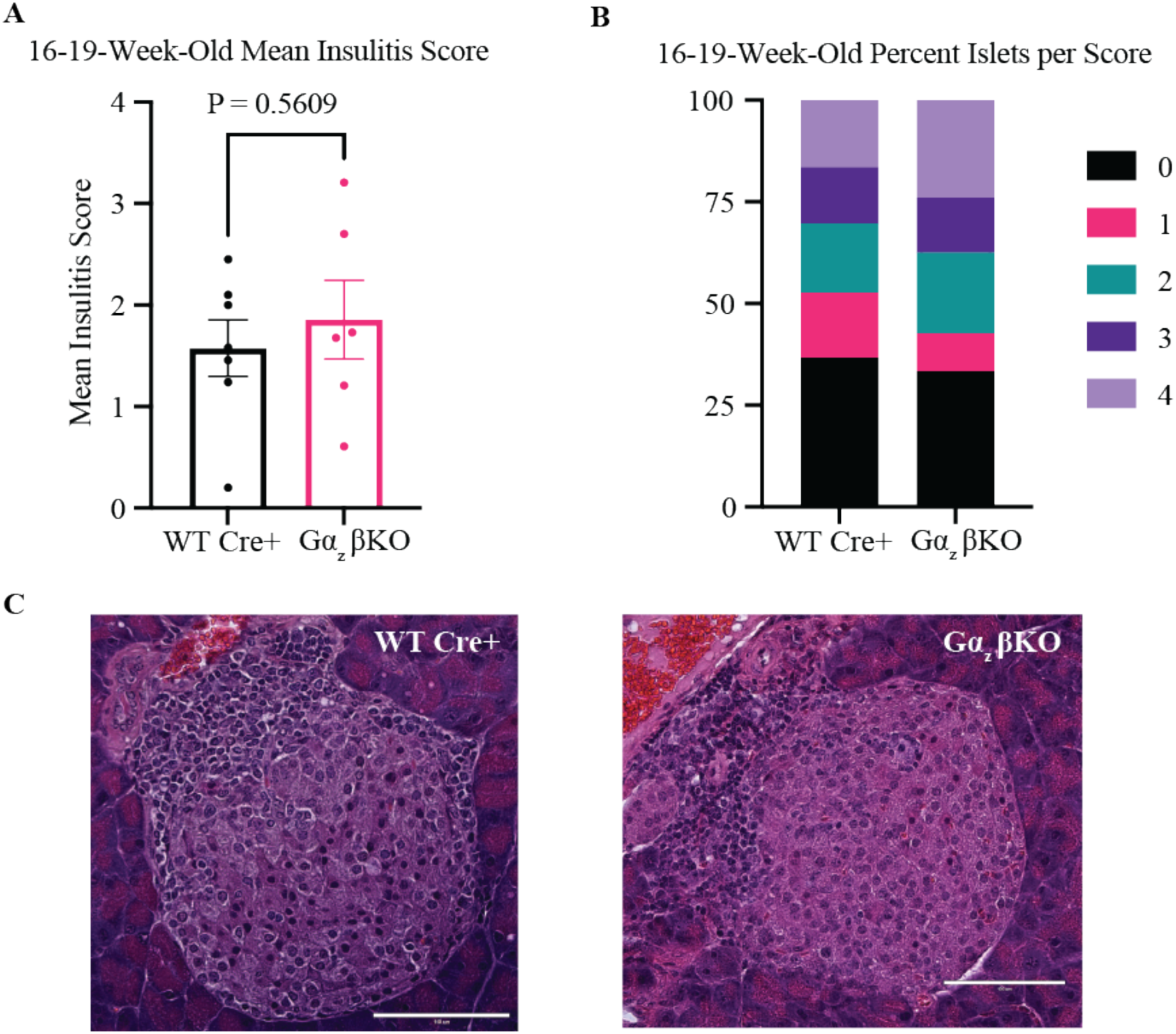
Female Gα_z_ βKO mice are not protected from immune-cell infiltration of the islet. A: Mean insulitis score of female WT Cre+ and Gα_z_ βKO NOD mice aged 16–19 weeks. Data represented as mean ± SEM. N=6-7 mice. Data were compared via unpaired, parametric two-tailed t test. B: Percentage of islets per score of 16–19-week-old female WT Cre+ and Gα_z_ βKO NOD mice shows the score distribution of islets between genotypes. C: Representative images of insulitis in female WT Cre+ and Gα_z_ βKO NOD mice.

### β-cell Gα_z_ loss does not alter β-cell proliferation, apoptosis, maturity, or insulin-positive pancreas area in female NOD mice

To determine if Gα_z_ βKO mice had improved β-cell health, we performed immunohistochemistry and immunofluorescence on dissected pancreas sections to quantify β-cell proliferation, apoptosis, maturity, and fractional area between female WT Cre+ and Gα_z_ βKO NOD mice. At 16-19 weeks-of-age, β-cell proliferation, as quantified by insulin+/Ki67+ nuclei, was not significantly different in Gα_z_ βKO females as compared to WT Cre+ controls (Figure 5A). At 16-19 weeks-of-age, β-cell apoptosis, as quantified by insulin+/TUNEL+ nuclei was not significantly different between WT Cre+ and Gα_z_ βKO NOD females (Figure 5B). β-cell maturity, as quantified by insulin+/urocortin-3 (Ucn3)+ cells, was not significantly different between WT Cre+ and Gα_z_ βKO NOD females either at 16-19 weeks-of-age (Figure 6A). Insulin-positive pancreas area, as quantified by insulin immunohistochemistry, was quantified at study end, and was not significantly different between WT Cre+ and Gα_z_ βKO NOD females (Figure 6B).

**Figure 5:**
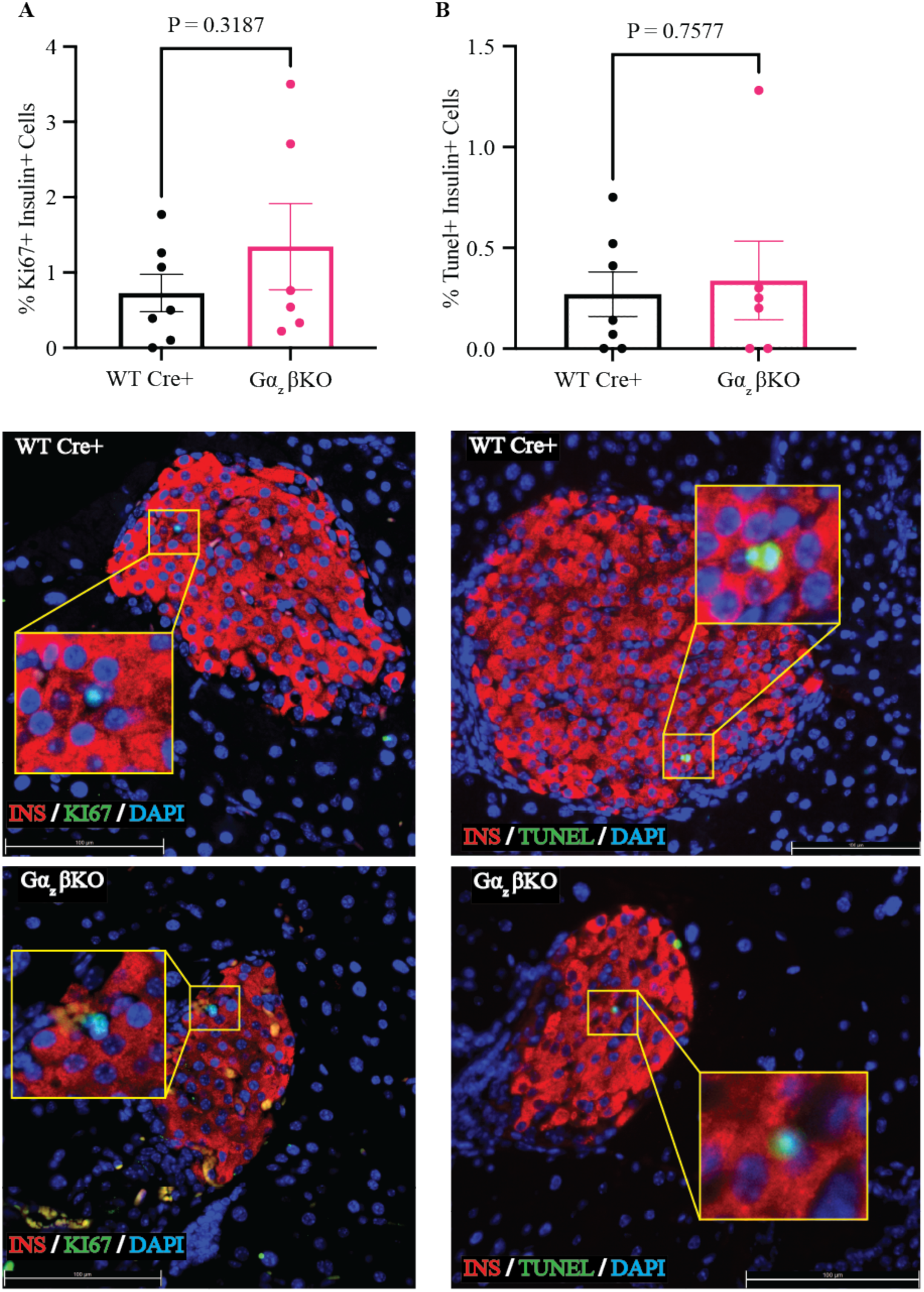
Female Gα_z_ βKO mice do not have altered β-cell proliferation or apoptosis compared to female WT Cre+ mice. A: β-cell Ki67 (via insulin+ Ki67+) to determine β-cell proliferation shows no significant difference between WT Cre+ and Gα_z_ βKO NOD female mice aged 16-19 weeks old. Data represented as mean ± SEM. N=6-7 mice. Data compared via unpaired parametric two-tailed t test. Representative images of β-cell Ki67 shown, with replicating β-cells in yellow boxes. B: β-cell TUNEL (via insulin+ TUNEL) to determine β-cell apoptosis shows no significant difference between WT Cre+ and Gα_z_ βKO NOD female mice aged 16-19-weeks old. Data represented as mean ± SEM. N=6-7 mice. Data compared via unpaired parametric two-tailed t test. Representative images of β-cell TUNEL shown, apoptotic β-cell boxed in yellow.

**Figure 6:**
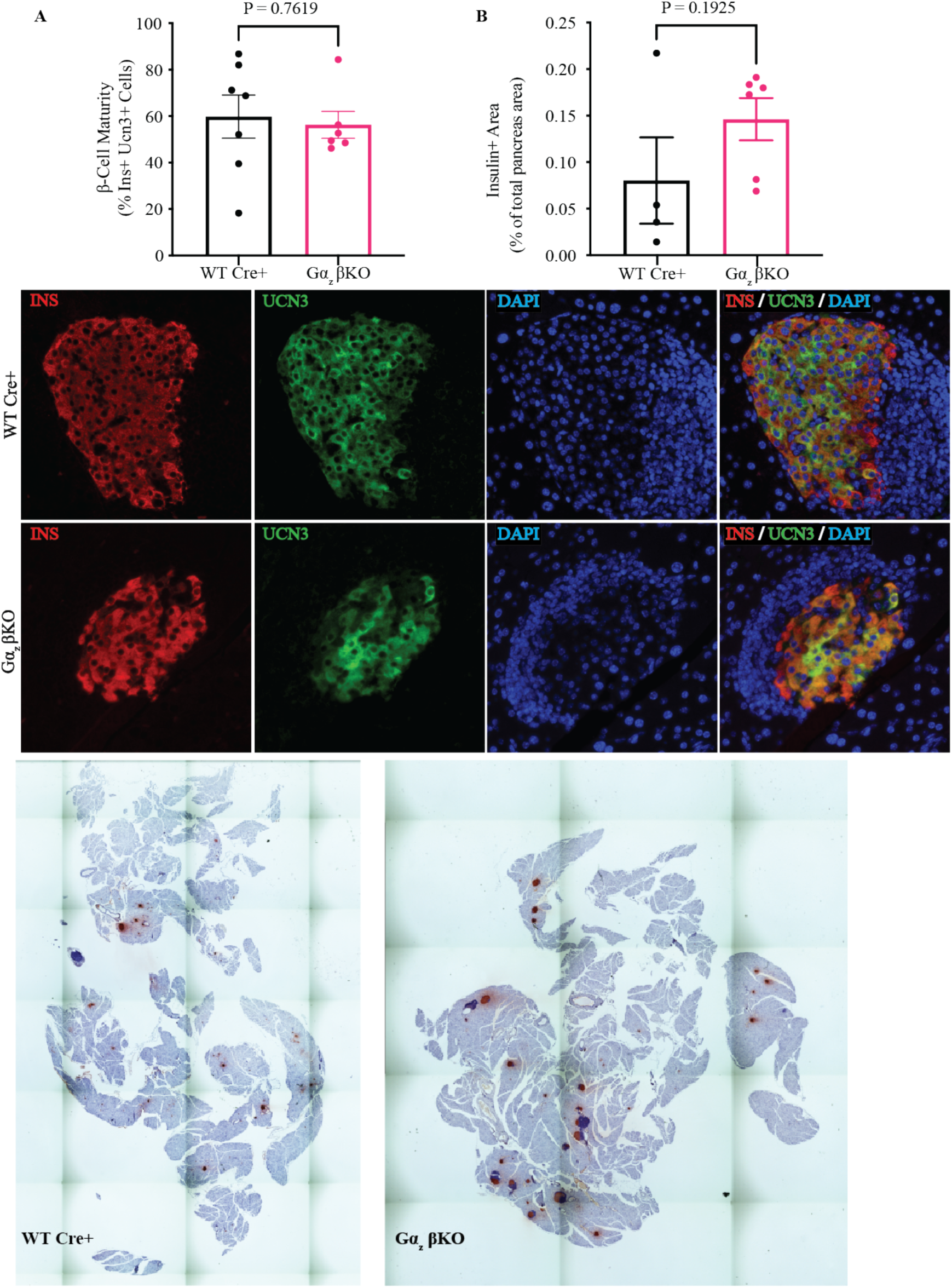
β-cell Gα_z_ loss does not alter β-cell maturity and area. A: Immunofluorescence for β-cell maturity (via percentage of insulin+ cells also positive for Ucn3) shows no significant difference between WT Cre+ and Gα_z_ βKO NOD female mice at 16-19 weeks of age. Data represented as mean ± SEM. N=6-7 mice. Data compared via unpaired t test, parametric, two-tailed. Representative images shown. B: Insulin IHC data for insulin+ pancreas area shows no significance between WT Cre+ and Gα_z_ βKO NOD female mice at study end. Data represented as mean ± SEM. N=4-6 mice. Data compared via unpaired t test, parametric, two-tailed. Representative images shown.

### Gα_z_ is expressed in α and δ cells in the NOD female islet

Following our findings that protection of NOD mice from diabetes development is not observed with β-cell-specific loss of Gα_z_, we performed co-immunohistochemistry on pancreas sections from wildtype NOD mice to determine if Gα_z_ is expressed in other islet endocrine cells. A machine-learning algorithm was used to determine protein colocalization between Gα_z_ and glucagon (for α-cell expression), Gα_z_ and insulin (for β-cell expression), and Gα_z_ and somatostatin (for δ-cell expression) (Fig 7). A Gα_z_ full-body knockout NOD mouse was used to confirm Gα_z_ antibody specificity and set thresholding for colocalization analysis. Our results reveal there is variable expression of Gα_z_ with each hormone among biological replicates, yet that Gα_z_ is expressed in all islet endocrine cell types tested (Table 1). On average, Gα_z_ co-localized with 17.69% of α-cells, 43.91% of β-cells, and 11.68% of δ-cells.

**Figure 7:**
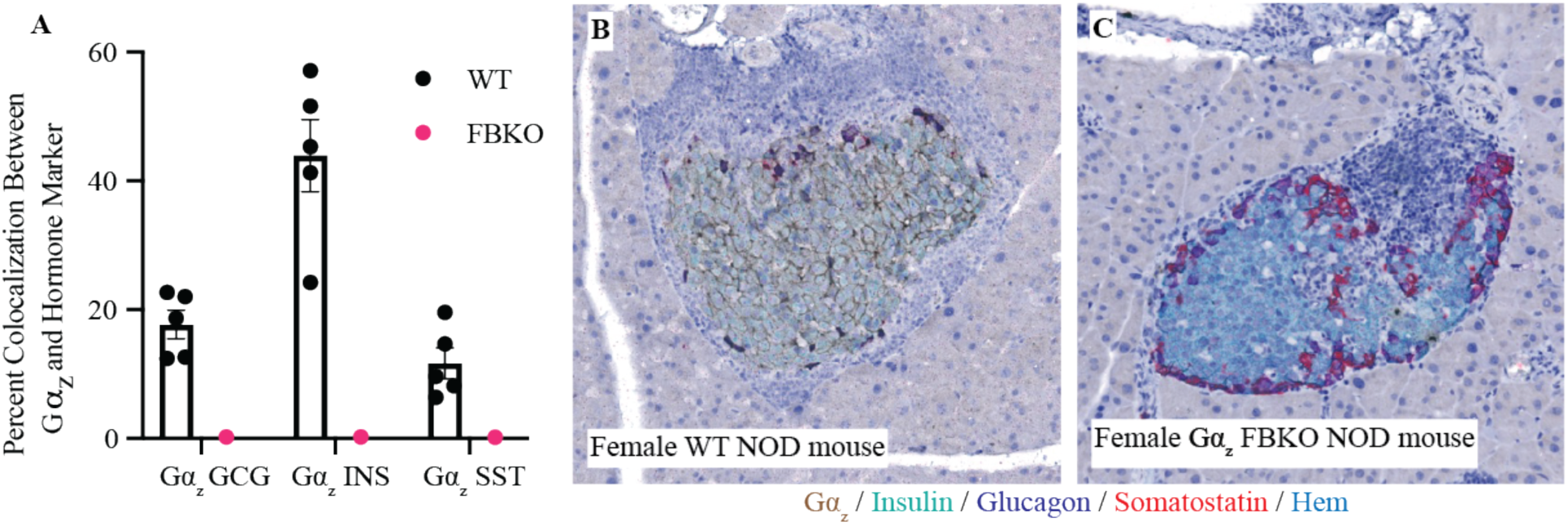
Co-immunohistochemistry shows Gα_z_ is expressed in α- and δ-cells in the pancreatic islet, not just β-cells. A: Graphical representation of the percent colocalization of Gα_z_ with each hormone for each mouse. Representative pictures shown for the WT NOD mouse (B) and Gα_z_ full-body knockout (FBKO) mouse (C). Data from TRIP Laboratory, UW Department of Pathology and Laboratory Medicine, UWCCC P30 CA014520.

**Table 1:** Average colocalization of Gα_z_ with glucagon (GCG), insulin (INS), or somatostatin (INS). 5 wildtype (WT) female NOD pancreas sections were stained and one full-body knockout of Gα_z_ to confirm antibody specificity. 10 islets were imaged per mouse, and the data represents the double positive of Gα_z_ with hormone colocalization, shown as average of each colocalization in the 10 islets imaged per mouse.

| **Mouse** | **Geno** | **Ave G*α*<sub>z</sub> GCG coloc.** | **Ave G*α*<sub>z</sub> INS coloc.** | **Ave G*α*<sub>z</sub> SST coloc.** |
|---|---|---|---|---|
| 1 | FBKO | 0.20% | 0.23% | 0.18% |
| 2 | WT | 18.70% | 41.25% | 19.58% |
| 3 | WT | 22.00% | 51.61% | 14.67% |
| 4 | WT | 22.70% | 57.12% | 9.63% |
| 5 | WT | 12.43% | 24.24% | 8.16% |
| 6 | WT | 12.61% | 45.34% | 6.39% |
|  | ave WT | 17.69% | 43.91% | 11.68% |

## Discussion

The goal of this longitudinal study was to test the hypothesis that protection against hyperglycemia development and improvements to β-cell health observed in the full-body Gα_z_ knockout female NOD mice are β-cell autonomous. Surprisingly, β-cell-specific Gα_z_ loss did not phenocopy the results observed in Fenske *et al.* 2017 (18), in which female full-body Gα_z_ knockout NOD mice were completely protected from developing hyperglycemia, disproving our central hypothesis. As indicated in the survival curve shown in Figure 1, approximately 29% of Gα_z_ βKO mice developed hyperglycemia by 35 weeks-of-age, as compared to 41% of WT Cre+ controls. While the percent of disease penetrance was lower in Gα_z_ βKO mice as compared to WT Cre+ controls, this difference was not statistically significant. Thus, β-cell-specific Gα_z_ loss is not sufficient to fully protect female NOD mice from overt hyperglycemia.

As compared to the ∼75% penetrance of hyperglycemia in female WT NOD mice in Fenske *et al*. 2017, the penetrance of disease in the WT Cre+ NOD mice used in this study was lower (∼40%), with 59% of WT Cre+ mice remaining disease-free by 35 weeks of age. The WT Cre+ NOD mice had a lower penetrance of disease compared to the WT NOD mice in our previous study describing the full-body knockout Gα_z_ model (18). Jax SNP genotyping confirmed >99% NOD sNP genetic background during the time of the longitudinal study for this paper, indicating that the lack of penetrance in the WT Cre+ NOD mice is not due to a loss of NOD genetic background. NOD disease penetrance is deeply dependent on environment, as disease incidence and time to disease development differs by colony and facility, though there is conflicting evidence on which environmental factors determine spontaneous insulitis development (22–26). Confirmation of near full NOD sNP presence indicates the lack of disease severity observed in histological analyses may be due to environmental effects on NOD disease penetrance and not a loss of the NOD genetic background. It may be possible that the use of Cre/loxP system to create a β-cell specific knockout altered NOD disease penetrance. However, there is conflicting evidence regarding Cre expression in the NOD mouse and diabetes development, with some literature showing that Cre expression prevents disease penetrance (27) and other literature showing that Cre expression does not impact disease penetrance (28).

The results of histological analyses to study the effects of β-cell-specific Gα_z_ loss on islet and β-cell health were not significantly different between WT Cre+ and Gα_z_ βKO NOD mice. There was no significant difference in insulitis at 16-19 weeks-of-age between WT Cre+ and Gα_z_ βKO NOD females, revealing β-cell-specific Gα_z_ loss is not sufficient to protect against immune cell infiltration into the islet. This result was surprising, as there was an appreciably large decrease in immune cell infiltration in the full-body Gα_z_ knockout NOD females (18). This lack of insulitis protection may indicate a change in immune cell phenotype between the full-body knockout and β-cell specific knockout models. We assessed β-cell area, proliferation, and apoptosis to determine if measurements of β-cell mass were altered. Again, this result differed from that observed in the full-body Gα_z_ knockout mice, with no significant differences in these measurements of β-cell mass as compared to WT Cre+ controls. Prior work has shown that initial immune-cell attack of β-cells may stimulate a β-cell proliferation response, though this proliferation response stops as disease progresses and β-cell mass decreases (29). It is possible that the 16-19-week-old age range is too late to observe meaningful β-cell proliferation in female NOD mice. Notably, immunofluorescence experiments highlighted a potential immune cell phenotype. Of note, there were TUNEL+ cells observed in the islet immune cell infiltrate, as well as small Ki67+ cells present within the islet. This may indicate immune cell apoptosis and proliferation occurring within the islets, though without a specific immune cell stain we cannot be certain.

One idea in the field of T1D pathophysiology is that β-cell identity may be changed during T1D and that dedifferentiation of β-cells may protect β-cells from immune-cell attack (30). We used Ucn3, a β-cell maturity marker (31), to assess the maturity of the β-cells in WT Cre+ and Gα_z_ βKO NOD mice. Ucn3 is a peptide hormone produced and secreted by β-cells, and can be used as a marker for functionally mature β-cells (31). Our results show that there are no changes to insulin+/Ucn3+ cells in Gα_z_ βKO mice compared to the WT Cre+ mice, indicating that we are not observing a β-cell dedifferentiation phenotype in our mice. This is not entirely surprising, as we did not see a change in immune-cell infiltration of the islet at either time point insulitis was assessed.

Despite no observed improvements to measurements of β-cell mass, maturity, apoptosis, proliferation, or insulitis severity, Gα_z_ βKO NOD mice had improved glucose tolerance at two distinct time points over the duration of the study. Gα_z_ βKO NOD mice had a reduced glucose AUC as compared to WT Cre+ mice at both 12-13 weeks-of-age and 28-29 weeks-of-age after an oral glucose bolus. This result shows β-cell-specific knockout of Gα_z_ allows for NOD mice to better mitigate acute oral glucose challenge. It is possible β-cell-specific Gα_z_ loss increases β-cell insulin secretion capacity, but *ex vivo* islet glucose-stimulated insulin secretion studies would be necessary to determine if this is the case.

Gene expression analyses (32) and islet secretion assays (33) are consistent with Gα_z_ expression in other islet endocrine cells. Our novel protein expression data shows that Gα_z_ is indeed expressed in α- and δ-cells, affirming that Gα_z_ signaling may play a role in α- and δ-cell function and secretion. Such a finding may explain why we did not replicate the full phenotype of the Gα_z_ full-body KO in the Gα_z_ βKO NOD model. There is an increasingly accepted notion that aberrant signaling from other islet endocrine cells, such as α- or δ-cells, may contribute to type 1 diabetes. Secretion of glucagon and GLP-1 by the α-cell, as well as δ-cell secretion of somatostatin, play key roles in regulating glycemia. α-cells from type 1 diabetic islets do not exhibit increased glucagon secretion despite a greater number of α-cells in the islet, and type 1 diabetic α-cells show altered gene expression (34). Recently published data from Li *et al*. shows an increase in δ-cell area in non-diabetic NOD mice as they age (35), suggesting that improved glucose tolerance in the Gα_z_ βKO NOD mice could be impacted by altered hormone secretion from α- and/or δ-cells.

Taken together, these results show that the protective effects of Gα_z_ loss on NOD mice diabetes development are not β-cell autonomous. The insufficient protection against hyperglycemia development and immune-cell infiltration of the islet, along with the lack of improvements to β-cell apoptosis, proliferation, maturity, and fractional pancreas area, indicate that Gα_z_ in other islet cell types is likely involved in NOD mouse diabetes development. It is possible that the discrepancy between Gα_z_ FBKO and βKO disease protection can be explained by the finding that Gα_z_ is expressed in α- and δ-cells. Of note, the specific improvements in glucose tolerance following oral glucose challenge may be β-cell autonomous, although further islet functional assays are needed to confirm the specific mechanisms underlying these findings. Overall, our findings highlight (1) how Gα_z_ in tissues beyond the β-cell must play a role in disease contribution in the NOD model of T1D and (2) the importance of studying autoimmune-mediated diabetes beyond a β-cell centric focus.

## Materials and Methods

### Animals

The Gα_z_ βKO NOD strain was generated by backcrossing Gα_z_ βKO mice in the C57BL/6J (<u>RRID:IMSR_JAX:000664</u>) strain, in which Cre is under the control of the rat insulin promoter [“InsPr-Cre” in (36)], with NOD (<u>RRID:IMSR_JAX:001976</u>) mice (The Jackson Laboratory) for 10 generations. The β-cell specificity of Gα_z_ loss was validated previously in the C57BL/6J strain (18). Single nucleotide polymorphism (sNP) genotyping was performed by The Jackson Laboratory to ensure preservation of NOD genetic background, revealing backcrossed mice were >99% NOD and <1% C57BL/6J. Breeding colonies were housed in a limited access, pathogen-free facility where all cages, enrichment, and water are sterilized prior to use on a 12 h light/dark cycle with ad libitum access to water and irradiated breeder chow (Teklad 2919, Envigo). Double heterozygous crosses were performed to obtain Gα_z_ βKO and wild-type Cre-positive controls (WT Cre+). Experimental animals were identified by genotyping for the floxed *Gnaz* gene and Cre transgene as described previously (18).

### Longitudinal Studies

Blood glucose measurements were collected weekly from 4 weeks of age up to 35 weeks of age using a blood glucose meter (AlphaTRAK) and rat/mouse-specific test strips as previously described (18). For the separate cohort of mice aged 16-19 weeks, random-fed blood glucoses were collected weekly 2 weeks prior to pancreas harvest using a blood glucose meter and test strips (AlphaTrak3). At the end of each study, pancreases were collected for paraffin embedding using a well-established protocol (37).

### Oral glucose tolerance tests (OGTTs)

Animals were fasted for 4-6 hours prior to oral gavage of 2 g/kg body weight (BW) glucose. Blood glucose measurements were taken by tail nick immediately prior to gavage and 5, 15, 30, 60, and 120 minutes following gavage.

### Whole Pancreas Collection

Following dissection, pancreata were kept in 10% formalin for 24-48 hours before being transferred to 70% ethanol until paraffin fixation by the University of Wisconsin Carbone Cancer Center (UWCCC) Experimental Animal Pathology Laboratory (University of Wisconsin Carbone Cancer Center Support Grant P30 CA014520). 5-micron serial sections were used in downstream analyses. For insulitis at 16-19 weeks-of-age, H&E staining was performed by the UW-Madison Experimental Animal Pathology Laboratory. Following staining, islets were imaged using an EVOS^®^ microscope on the brightfield setting. Quantification of immune infiltration was performed using a numerical scoring system, as previously described (18). Islets were scored for immune cell infiltration on a scale of 0 (no immune cell infiltration) to 4 (complete immune cell infiltration). The data represents the mean insulitis score of each mouse.

### β-cell Proliferation

Pancreas sections were deparaffinized and then underwent an antigen retrieval using 0.1 M citrate buffer pH 6.0. Following antigen retrieval, sections were washed twice with PBS and permeabilized in 0.1% Triton in PBS for 15 minutes. Slides were washed twice with PBS and then blocked for 60 minutes at room temperature using Dako Protein Block Serum-Free (Catalog X0909). Sections were washed two times with PBS, then incubated with primary antibodies (Fitzgerald Insulin 20-IP35 guinea pig (<u>RRID:AB_231771</u>) diluted 1:2500 and Cell Signaling Technology Ki67 9129 rabbit (<u>RRID:AB_2687446</u>) diluted 1:100 in Dako S-3022) overnight at 4 °C. Following overnight incubation, sections were washed twice with 0.05% Tween-20 in PBS, incubated in the dark with secondary antibodies (AF488 anti-guinea pig Jackson 706545148 (<u>RRID:AB_2340472</u>) prepared at 50% concentration diluted 1:100 and AF647 anti-rabbit Invitrogen A31573 (<u>RRID: AB_2536183</u>) diluted 1:300 in Dako S-3022) for 45 minutes at room temperature, then washed once with 0.05% Tween-20 in PBS and twice with PBS. Vectashield with DAPI (Vector Laboratories H-1800-10) was added to the sections, a coverslip was added, and slides were kept in the dark at 4°C until imaging. A maximum of 21 islets was per section/ mouse was imaged, and images were taken and quantified as described below for β-cell apoptosis.

### β-cell TdT-mediated dUTP Nick-End Labeling (TUNEL) Assay

β-cell apoptosis was determined using the DeadEnd™ Fluorometric TUNEL System (Catalog G3250) from Promega. Pancreas sections were deparaffinized and washed twice with PBS followed by a 15-minute permeabilization with 0.1% Triton. Sections were then washed twice with PBS, equilibrated with equilibration buffer, then incubated with TdT reaction mix in the dark for 1 hour in a humidified chamber at 37 °C. Light exposure to the sections was minimized from here on. Following incubation with TdT reaction mix, the reaction was stopped via SSC reagent for 15 minutes. Sections were washed twice with PBS, blocked for 30 minutes at room temperature using Dako Protein Block Serum-Free (Catalog X0909), washed twice with PBS, and then incubated with primary antibody (Fitzgerald Insulin 20-IP35 guinea pig diluted 1:2500 in Dako) overnight at 4 °C. Following the overnight incubation, sections were washed twice with 0.05% Tween-20, incubated with secondary antibody (AF647 anti-guinea pig Invitrogen A21450 (<u>RRID:AB_2535867</u>) diluted 1:500 in Dako) for 30 minutes at room temperature, washed once with 0.05% Tween-20, then twice with PBS. Vectashield with DAPI (Vector Laboratories H-1800-10) was added to the sections, a coverslip was placed over the sections, and sections were kept in the dark at 4°C until imaging. Images were taken within a week using a Leica DMi8 inverted microscope. Islets were imaged at 40x magnification, and a maximum of 15 islets per section/mouse were imaged. Each data point represents the mean percentage of β-cell apoptosis of each mouse.

### β-cell Maturity

Pancreas sections were baked at 60°C for 1 hour in a hybridizer and deparaffinized. Sections then underwent antigen retrieval in citrate buffer (0.1M, pH 6.0). After antigen retrieval, sections were washed twice with PBS, permeabilized for 15 minutes in 0.1% Triton-X-100 in PBS, and washed 2 more times in PBS. They were then blocked for 30 minutes in Dako serum-free protein block (catalog X0909), washed twice in PBS, and incubated overnight at 4°C in primary antibodies (Fitzgerald Insulin guinea pig catalog 20-IP35 diluted 1:2500 and Phoenix UCN3 rabbit catalog H-019-29 (<u>RRID:AB_2923425</u>) diluted 1:300 in Dako antibody diluent catalog S-3022). Following overnight incubation, slides were washed twice with 0.05% Tween-20 diluted in PBS, incubated for 45 minutes in the dark in secondary antibody (AF 488 anti-guinea pig Jackson 706545148 prepared at 50% concentration diluted 1:100 and AF 647 anti-rabbit Invitrogen A31573 1:400 diluted in Dako antibody diluent catalog S-3022), then washed once in 0.05% Tween-20 in PBS and twice in PBS. Vectashield DAPI mounting buffer (Vector Laboratories H-1800-10) was added to slides, which were then covered with a coverslip and sealed with clear nail polish. Slides were kept in the dark at 4°C until imaging. Images were taken on a Leica DMi8 inverted microscope. Islet pictures were taken at 40x magnification, and a maximum of 22 islet pictures per section/mouse were taken. The percentage of β-cells that were UCN3-positive was calculated by counting the number of insulin-positive cells and the number of insulin-positive, UCN3-positive cells.

### β-cell Area

For insulin IHC to calculate β-cell fractional area, a 1:500 dilution of guinea pig anti-insulin primary antibody (Dako, discontinued) and 1:2000 goat anti-guinea pig HRP-coupled secondary antibody (Cell Signaling) were used, and slides processed and imaged as previously described (17,18,38). Islets from the entire pancreas section area were quantified.

### IHC Multiplex for Gα_z_ Colocalization

Automated immunohistochemistry was conducted using the Ventana Discovery Ultra BioMarker Platform (Ventana Medical Systems). Deparaffinization was performed, followed by heat-induced epitope retrieval using cell conditioner 2 buffer (Ventana #950-223), heated for 16 minutes at 95°C. Slides were then stained in sequence as indicated on the Table below (Table 2) to achieve the multiplex IHC stain. A denaturing step was performed with Discovery Inhibitor (Ventana #760-4840) in between each antibody iteration. Slides were counterstained with Harris hematoxylin and coverslipped.

**Table 2:** Staining sequence for multiplex IHC.

| Iteration | Antibody | Dilution | Time | Temp. |
|---|---|---|---|---|
| 1 | Primary: GNAZ (ThermoFisher Catalog- PA5-28318) RRID:AB_2545794 | 1:250 in casein antibody diluent (Ventana cat# 760-219) | 36 min | 37°C |
|  | Secondary: Discovery OmniMap anti-Rabbit HQ (Ventana, Catalog- 760-4815) RRID:AB_2811171 | RTU | 48 min | 37°C |
|  | Amplification: anti-HQ-HRP (Ventana #760-4820) RRID:AB_3068525 | RTU | 12 min |  |
|  | Detection: Discovery ChromoMap DAB (Ventana #760-159) | RTU |  |  |
| 2 | Primary: Glucagon (Abcam, Catalog – ab92517) RRID:AB_10561971 | 1:5,000 in Da Vince Green (BioCare Medical #PD900H) | 20 min | 37°C |
|  | Secondary: Discovery OmniMap anti-rabbit horseradish peroxidase (Ventana #760-4311) RRID:AB_2811043 | RTU | 8 min | 37°C |
|  | Detection: Discovery purple HRP (Ventana #760-229) | RTU | 20 min |  |
| 3 | Primary: Insulin (Cell Signaling Technology, catalog-3014) RRID:AB_2126503 | 1:10,000 in Da Vince Green (BioCare Medical #PD900H) | 44 min | 37°C |
|  | Secondary: Discovery OmniMap anti-rabbit horseradish peroxidase (Ventana #760-4311) | RTU | 16 min | 37°C |
|  | Detection: Discovery Teal HRP (Ventana #760-247) | RTU | 20 min |  |
| 4 | Primary: Somatostatin (Cell Signaling Technology, Catalog- 72602) RRID:AB_3750848 | 1:10,000 in Da Vince Green (BioCare Medical #PD900H) | 32 min | 37°C |
|  | Secondary: Discovery UltraMap anti-Rabbit AP (Ventana #760-4314) RRID:AB_3761461 | RTU | 16 min |  |
|  | Detection: Discovery Naphthol/Fast red (Ventana #760-228) | RTU | 20 min |  |

### Imaging and Image Analysis to Determine Gα_z_ Colocalization

To determine Gα_z_ protein expression colocalization in glucagon, insulin, and somatostatin expressing cells in pancreatic islets, the multiplexed IHC-stained tissue sections were imaged with a Nuance multispectral microscope (Akoya/Quanterix, MA) and analyzed using inForm software v2.4.8 (Akoya/Quanterix, MA). Images were taken at 20x. and a spectral library algorithm was built to recognize each chromogen using Nuance software v3.0.2 (Akoya/Quanterix, MA). For imaging experimental slides, 10 islets were selected for imaging/ cube generation per slide/ mouse. Representative islets were selected with all 5 chromogens present in each islet (except for the negative control Gα_z_ knockout slide, in which there was little-to-no Dab stain). Using inForm image analysis software, algorithms were created to identify co-localization of Gα_z_ stain with glucagon, insulin, or somatostatin. Approximately ∼10% of imaged cubes were used to train the algorithms, including some from the negative control Gα_z_ knockout slide. Training was based on continuous hormone-stained islet areas. The scoring result was based on double positivity using the equation: (colocalization of two proteins / total H&E cells) x 100. A batch analysis was used to run each algorithm on all islet spectral cubes. The data is reported as double positive Gα_z_ and hormone colocalization, shown as the average of each colocalization in the 10 islets imaged per mouse.

## Statistical Analysis

GraphPad Prism (version 10.3.0) was used for statistical analyses in graphs. Specific statistical methods are described in figure legends.

## Acknowledgements

We thank previous members of the Kimple Lab for the prior work that has led to this paper, and both the Kimple and the Dawn B. Davis Lab for experimental and intellectual support throughout this project. We thank Molly Mulcahy, Rodsy Modhurima, and Jojo Maier for their support during this project. We thank the Veterans’ Affairs Animal Research Facility staff and support for animal housing and caretaking, without which this project would not be possible.

This work was supported in part by Merit Review Award I01BX005804 and Research Career Scientist Award IK6BX006804 from the U.S. Department of Veterans Affairs (to M.E.K.), and National Institutes of Health award R01DK137505 (to M.E.K). This work was also funded by support from the National Institute of General Medical Sciences of the National Institutes of Health under the Award Number T32GM141013 (to A.E.A.).

The authors wish to thank University of Wisconsin-Madison Translational Research Initiatives in Pathology Laboratory (TRIPath Core Facility, RRID:SCR_028868), supported by the UW Department of Pathology and Laboratory Medicine, UWCCC (P30 CA014520), and the Office of The Director-NIH (S10 OD038136, S10 OD023526) for the use of its facilities and research services, including immunohistochemistry, imaging and image analysis services. The authors also wish to thank the facilities and services provided by the UWCCC Experimental Animal Pathology Laboratory, supported by P30 CA014520.

The content is solely the responsibility of the authors and does not necessarily represent the official views of the National Institutes of Health, the U.S. Department of Veterans Affairs, or the United States Government.

